# A Study on Strain-Level SNV Signatures in Tongue Coating Microbiota Associated with Halitosis

**DOI:** 10.64898/2026.12.16.774444

**Authors:** Xiang Li, Haishan Zhang, Xiaojun Wang, Honglin Qin, Lan Nan, Zanjun Wei, Zhong Kuang, Xiaojuan Zeng, Xiaochun Chen

**Author notes:** These authors contributed equally to this study (Xiang Li, Haishan Zhang, Xiaojun Wang). Correspondence: Xiaojuan Zeng; Xiaochun Chen.

## Abstract

**Objectives:** To assess how strain-level variation within the tongue coating microbiome in relation to halitosis-associated microbial dysbiosis and sulfur metabolic potential.

**Methods:** We explored contributions of tongue-coating microbial dysbiosis and strain-level SNV variation to sulfur metabolism and volatile sulfur compounds production via metagenomic profiling of 60 young adults, comprising 33 individuals with halitosis and 27 non-halitosis controls. Candidate antimicrobial peptides (AMP) were profiled for differential peptide features and assess their associations with odor-associated bacteria.

**Results:** The halitosis group exhibited sparsely connected microbial networks with clear modularity, and *Eubacterium sulci*, *Mogibacterium diversum* and *Alloprevotella tannerae* formed a tightly correlated subnetwork. Further strain-level analysis identified shared SNVs, including SNV8 and SNV31, that were associated with enrichment of these three odor-associated bacteria, which were further linked to enhanced sulfur amino acid biosynthesis and may thereby contribute to the production of multiple odor-related gases. Five-fold cross-validation confirmed good diagnostic performance of halitosis, achieving AUCs of 0.856 (95% CI: 0.741-0.951) for the species-only model and 0.861 (95% CI: 0.756-0.948) for the species-plus-SNV model. Beyond bacterial features, AMP profiling revealed peptide signatures inversely associated with most odor-associated bacteria, which were specifically present in a subset of non-halitosis samples.

**Conclusions:** These findings clarify microbial mechanisms underlying oral malodor and uncover the combined predictive value of microbial taxa, strain variants and AMPs, offering new perspectives for the diagnosis and microbiome-targeted management of halitosis.

## 1 Introduction

Halitosis is a common yet frequently overlooked complaint in clinical dentistry [1, 2] and is generally classified into genuine halitosis and pseudo-halitosis [3]. Volatile sulfur compounds (VSCs), including hydrogen sulfide, methanethiol, and dimethyl sulfide, are currently considered the principal odorants contributing to halitosis [4, 5]. They have long been used for the diagnosis of halitosis. In addition, certain cases of pathological oral malodor may be associated with non-sulfur volatile organic compounds (VOCs) linked to systemic diseases [6], further indicating the etiological heterogeneity of halitosis. Therefore, it is necessary to investigate the impact of local factors within the oral cavity on the formation of halitosis, in order to provide a basis for non-invasive assessment and risk identification.

Halitosis is closely associated with the local ecological conditions of the oral cavity. Researches showed that human dental plaque could metabolize sulfur-containing amino acid substrates, such as cysteine, cystine, and methionine, thereby supporting substrate-dependent bacterial catabolism as an important biochemical basis of halitosis formation [7]. Tongue coating has received particular attention in halitosis research because the papillary and fissured tongue dorsum provides a retentive, relatively anaerobic microenvironment for VSC-producing bacteria and sulfur-containing substrates [8, 9]. Metatranscriptomic analysis of tongue biofilm revealed distinct functional activity patterns associated with halitosis [10], while integrated metagenomic and metabolomic analysis of tongue coating identified halitosis-related microbial and metabolic characteristics within this niche [11]. Furthermore, multi-niche microbiota profiling suggested potential interactions between periodontal-associated communities and tongue microbial ecology in relation to oral malodour [12]. These studies collectively indicated that halitosis reflected the interaction among microbial metabolism, substrate availability, and local intraoral niches.

Explanations of the intraoral mechanisms underlying halitosis in previous studies remain limited by the populations characteristic. For example, studies examining halitosis prevalence and its associated factors in Chinese adults have included participants across broad age ranges, such as 22-70 years [13] and 18-71 years [14]. Further evidence has reported age-related increases in halitosis prevalence, suggesting that age may influence the distribution of halitosis-related factors [15, 16]. Therefore, such studies spanning a broad age range may introduce significant heterogeneity because the processes under investigation can be influenced by age-related confounders, including periodontal conditions, smoking and alcohol exposure, and salivary function. Moreover, pediatric dental studies may reduce some age-related confounding factors, but it remains influenced by oral development and the process of tooth replacement [17, 18]. In contrast, young adults generally have relatively stable permanent dentition, while age-related tooth loss, severe periodontal destruction, and cumulative age-related oral changes remain relatively limited [19]. Therefore, young adults can serve as suitable subjects for research into halitosis mechanisms.

The tongue-coating microbiome is highly responsive to environmental and behavioral factors, and such perturbations may lead to oral dysbiosis relevant to malodor formation [20]. Building on these local ecological findings, recent halitosis research has increasingly shifted from taxonomic description toward multi-layered mechanistic interpretation. VSCs are mainly produced by Gram-negative anaerobic bacteria through the metabolism of sulfur-containing amino acids [21], and alterations in genera such as *Prevotella* and *Alloprevotella* have been associated with elevated H2S and CH4S levels [22]. In a recent study of halitosis subjects without other oral diseases, Zhang *et al.* [11] reported increased tongue-coating microbial richness and diversity, together with elevated levels of indole-3-acetic acid, ornithine, and L-tryptophan in halitosis samples, suggesting that halitosis involves both microbial functional shifts and malodor-related metabolic changes. Nevertheless, most of the microbiome studies on halitosis in these papers focused on community composition, genus and species-level differences, and broad functional profiles, while intra-species genetic heterogeneity remains insufficiently explored. Given that different strains of the same bacterial species exhibit significant genetic and functional heterogeneity [23], single-nucleotide variant (SNV)-based strain-level analysis may provide a higher-resolution strategy for resolving intra-species variation and identifying refined microbial signatures associated with halitosis [24, 25]. Specific research is needed to more clearly reveal the characteristics of the metabolic potential of the specific strains related to odors.

Regulating the oral microbial community is a key strategy for controlling oral odors, and chemical antibacterial agents such as chlorhexidine and triclosan can alleviate oral odors [26]. However, their long-term use may be constrained by potential cytotoxicity and concerns regarding antimicrobial resistance. Antimicrobial peptides (AMPs), as innate immune effectors and regulators of host-associated microbial communities, have emerged as potential modulators of oral microbial ecology [27, 28]. Recent oral-care studies showed that AMP-containing products could inhibit key oral pathogens, including *Fusobacterium nucleatum* and *Porphyromonas gingivalis*, reduce VSC levels, and reshape oral microbial composition by increasing commensal bacteria [29, 30]. Although these studies suggested that AMPs may help reshape the oral microbiota, it remains unclear whether halitosis-associated microbial dysbiosis is accompanied by coordinated changes in specific AMP molecules.

In summary, the objective of this study was to analyze microbial biomarkers associated with halitosis and their potential molecular mechanisms based on metagenomic sequencing data, with a focus on comparing halitosis interventions targeting key SNV loci and AMPs expression.

## 2 Materials and Methods

### 2.1 Research subjects

This study included tongue coating samples from 60 subjects. Based on the detection of VSCs, 33 samples with high VSC levels were classified as halitosis samples, while 27 samples with low VSC levels were classified as non-halitosis samples. The average ages were 19.91 ± 1.44 and 19.96 ± 1.22 years, respectively. Detailed information was collected through face-to-face questionnaires adopted from a previous published study, covering demographics, medical history, medication use, and lifestyle factors [31]. All participants provided written informed consent. Exclusion criteria included periodontal scaling within the past month; non-surgical or surgical periodontal treatment within the past six months; cardiovascular, immune, or infectious diseases; and recent use of medications affecting periodontal status. Before sampling, subjects should avoid eating, drinking, brushing their teeth, rinsing their mouths, and chewing gum. Using a sterile tongue scraper or cotton swab, tongue coating samples were collected from the middle to posterior part of the dorsal tongue, immediately placed into sterile sampling tubes, and stored at a low temperature. All samples were stored at −80°C prior to the experiment for subsequent analysis.

### 2.2 DNA extraction and metagenomic library preparation

Microbial DNA was extracted from all tongue-coating samples using the DNeasy PowerSoil Kit (Qiagen, Germany) according to the manufacturer’s protocol. Briefly, samples were thawed on ice and transferred into bead-beating tubes for homogenization and microbial cell disruption, followed by chemical lysis, inhibitor removal, DNA binding, washing, and elution. The concentration, purity, and integrity of the extracted DNA were assessed using a Qubit 4.0 Fluorometer, a NanoDrop spectrophotometer, and agarose gel electrophoresis, respectively. Only DNA samples that met the quality requirements were used for subsequent library construction. For each sample, 0.2 μg of genomic DNA was used as the input material for library preparation. Genomic DNA was fragmented by sonication to an average size of approximately 350 bp, followed by end-polishing/end repair, A-tailing, and ligation with full-length adapters compatible with the Illumina sequencing platform. The adapter-ligated fragments were subjected to PCR amplification, and the PCR products were purified using the AMPure XP beads. Library quality was assessed using an Agilent 5400 Fragment Analyzer system and quantified by qPCR. Qualified libraries were pooled according to effective library concentration and the required data output, and then sequenced on an Illumina high-throughput sequencing platform using a PE150 strategy to generate 150-bp paired-end reads.

### 2.3 Sequencing data processing and taxonomic profiling

Raw fluorescence image files generated by the Illumina sequencing platform were converted into raw sequence reads by base calling, and the resulting reads were stored in FASTQ format, containing both sequence information and corresponding quality scores. Raw reads were quality-controlled and filtered using fastp software version 0.23.1. Paired reads were discarded if either read contained adapter contamination, had an uncertain base proportion exceeding 10%, or had a low-quality base proportion exceeding 50%, with low-quality bases defined as those with a Phred quality score below 5. Human-derived reads were removed by alignment against the human reference genome, and the remaining high-quality non-human reads were retained as microbial metagenomic clean reads for downstream analyses. Species-level taxonomic classification and annotation were performed using Kraken2 software version 2.0.8-beta. Kraken2 uses a k-mer-based classification strategy to assign sequencing reads to microbial taxa based on a reference database constructed from RefSeq. Classification results from all samples were summarized at the species level, and a read-based species relative abundance matrix was generated for subsequent analysis.

### 2.4 Microbial diversity analysis

Potential batch effects in the species-level abundance profiles were evaluated using the MMUPHin package [32]. Bray–Curtis dissimilarity-based Principal Coordinates Analysis (PCoA) was performed to compare microbial community patterns before and after batch-effect adjustment. Alpha diversity was estimated using the Shannon and Simpson indices based on the species-level abundance matrix. Beta diversity was assessed using Bray–Curtis dissimilarity and visualized by PCoA. Overall differences in microbial community structure between groups were statistically evaluated using Permutational Multivariate Analysis of Variance (PERMANOVA) with 9,999 permutations.

### 2.5 Metagenomic functional annotation and differential analysis of metabolic pathways

To investigate microbial functional characteristics associated with halitosis, metagenomic functional profiling was performed using HUMAnN2. Gene family profiles were generated from metagenomic sequencing reads and subsequently mapped to MetaCyc metabolic pathways to obtain pathway abundance profiles for each sample. Pathway abundance profiles were normalized to relative abundance prior to downstream statistical analysis. Differential pathway analysis was performed using MaAsLin2, with halitosis status as the main explanatory variable and potential confounding factors included as covariates. Boxplots were generated to visualize the abundance distributions of significant differential pathways between groups.

### 2.6 Analysis of single nucleotide variation sites

Single nucleotide variants (SNVs) were obtained from shotgun metagenomic sequencing data using a reference-based microbial variant-profiling approach. Briefly, high-quality non-human reads were aligned to microbial reference genomes, and nucleotide variants supported by mapped reads were identified and assigned to the corresponding microbial taxa or genomic loci according to the reference genome annotation. Differential SNVs, bacterial species, and metabolic pathways between the halitosis and control groups were screened, and selected features were further used for correlation analysis. Spearman correlation analysis was performed to evaluate associations among SNVs, microorganisms, metabolic pathways, and VSC gases. Correlations with an absolute Spearman correlation coefficient greater than 0.4 and *P* < 0.05 were considered meaningful associations. Finally, a Sankey diagram was constructed to visualize the multi-layer relationships across these data layers.

### 2.7 Construction of the halitosis classification model

To construct a halitosis classification model while minimizing information leakage during feature selection, a nested repeated five-fold cross-validation framework was applied. In each outer training fold, bacterial species were first screened using MaAsLin2 with adjustment for age, gender, body mass index (BMI), and gingival index (GI), and species showing nominal associations with halitosis were further evaluated by univariate receiver operating characteristic analysis within the same training fold. Species with an area under the curve ≥ 0.70 were retained as fold-specific candidate bacterial predictors and used to train a random forest classifier, with model tuning performed by internal five-fold cross-validation. To assess whether strain-level genetic variation provided additional discriminatory information, five selected SNV features were incorporated with the fold-specific bacterial predictors to construct a combined species-plus-SNV model. Out-of-fold predicted probabilities from repeated cross-validation were used to evaluate model performance, including AUC with 95% confidence intervals, accuracy, precision, recall, and F1 score. Variable importance was summarized using stability-adjusted importance scores, which incorporated both the magnitude of feature importance and the frequency of feature occurrence across resampling iterations.

### 2.8 Differential profiling of halitosis-associated AMPs and their microbial associations

After obtaining the candidate antimicrobial peptides (c_AMPs) abundance matrix from metagenomic data, this study compared thecompositional characteristics of c_AMPs between the halitosisandnon-halitosis groups using a Venn diagram. Features with a detection rate below 5% across all samples were excluded. The Wilcoxon rank-sum test was then applied to assess differences in abundance distribution between the two groups, and log₂ fold change (log₂FC) was calculated to quantify the magnitude of change. Features meeting the criteria of *P* < 0.05 and |log₂FC| > 1 were defined as differential c_AMPs and visualized using a volcano plot. Subsequently, the top 10 most significant differential features, ranked by ascending P value, were selected as important c_AMPs (ic_AMPs). Spearman correlation analysis was performed to evaluate their associations with candidate halitosis-related bacteria, with multiple testing correction applied using the Benjamini-Hochberg method. Raincloud plots were then used to display the abundance distribution and detection characteristics of key ic_AMPs between groups. Additionally, the sequences of ic_AMPs significantly correlated with candidate halitosis-related bacteria were further subjected to BLASTP alignment to preliminarily infer their potential biological functions.

### 2.9 Statistical analysis

Continuous variables are presented as mean ± standard deviation (SD), while categorical variables are expressed as counts and percentages (%). Various statistical tests, including the Wilcoxon rank-sum test and the chi-square test, were applied based on data type, normality, and homogeneity of variance. All statistical analyses were performed using R software (version 4.5.0), and data visualization was implemented using the ggplot2 package (version 4.0.1). Benjamini–Hochberg correction was applied where appropriate to control the false discovery rate, and FDR-adjusted *P* values < 0.05 were considered statistically significant. Results significant only at the raw two-sided *P*-value < 0.05 level were interpreted as nominally significant.

## 3 Results

### 3.1 Cohort characteristics

As shown in Supplementary Table S1, This study included a total of 60 subjects, comprising 33 cases in the halitosis group and 27 cases in the non-halitosis group. There were no statistically significant differences between the two groups in terms of gender, age, BMI, and DMFT (*P* > 0.05), indicating that the basic characteristics of the two groups were comparable. Apart from the VSCs used to determine halitosis, the halitosis group exhibited higher scores in GI and tongue coating compared to the non-halitosis group, with the differences in tongue coating scores being particularly significant (*P* < 0.001).

### 3.2 Diversity and overall distribution patterns of the tongue-coating microbiome

There was no significant change in the overall distribution of samples before and after batch correction, nor was there any notable rearrangement of community structure. This suggests that the sequencing batch effect had a minimal impact on the overall variation in the metagenomic data (Supplementary Fig. 1). Fig. 1A presents the α-diversity results across different groups. The Shannon index was significantly higher in the halitosis group compared to the non-halitosis group, whereas no significant difference was observed in the Simpson index between the two groups. Additionally, principal coordinate analysis (PCoA) based on Bray-Curtis distances revealed a significant difference in oral microbial community structure between the halitosis and non-halitosis groups (R² = 0.061, *P* = 0.019; Fig. 1B), with PCoA1 and PCoA2 explaining 32.56% and 24.17% of the total variation, respectively. Regarding taxonomic composition, the dominant taxa in the halitosis group are *Neisseria flavescens*, *Prevotella pallens*, and *Porphyromonas somerae*, with *P.pallens*, *Alloprevotella tannerae*, and *Prevotella melaninogenica* further elevated in this group (Fig. 1C).

**Fig. 1.**
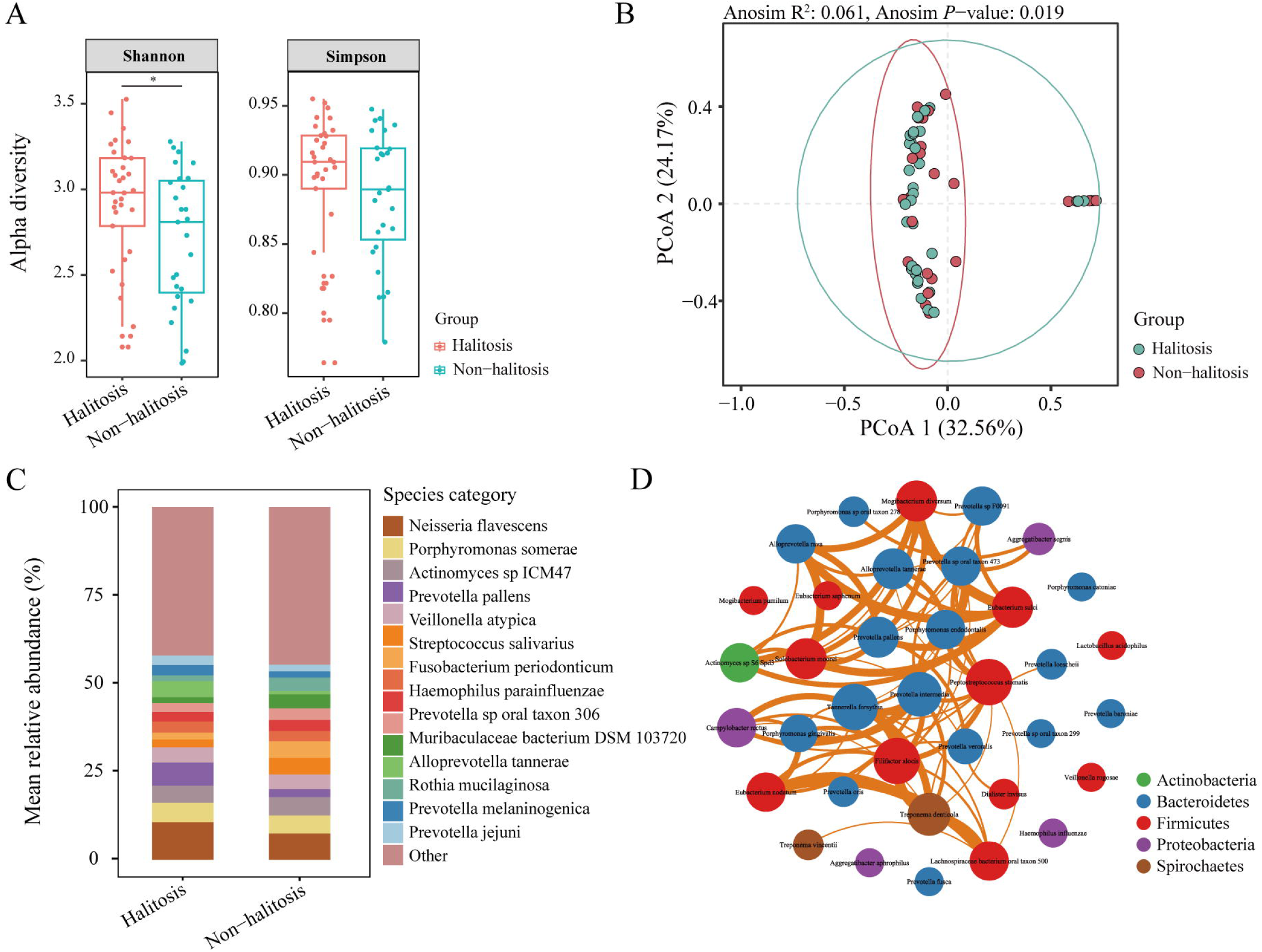
Oral microbiota diversity and composition across the groups. (A) Comparison of α-diversity using the Shannon and Simpson indices; (B) Variation in the tongue-coating microbiome composition among groups based on Unifrac distances at Species level; (C) Community structure of intestinal microbiota at the species level across different groups; (D) Visualization of the species-level co-occurrence network of bacterial communities in the halitosis group. Nodes represent bacterial species, and the color of the nodes indicates their classification at the phylum level.

### 3.3 Co-occurrence network characteristics of differential microbes in halitosis groups

For the halitosis group, a differential microbial co-occurrence network was constructed at the species level (Fig. 1D), displaying only strong and significant Spearman correlations (|r| > 0.6, *P* < 0.05). This network comprises 36 nodes and 73 edges, with an average degree of 4.056, an average weighted degree of 2.781, and a network density of 0.116. These metrics indicate that the overall co-occurrence associations among differential microbiota in the halitosis group are relatively sparse, featuring only localized, small-scale co-occurrence interactions among species. The network modularity index is 0.456, and the average clustering coefficient is 0.643, suggesting the presence of a modular structure and strong local clustering within the network. The main network contains 13 nodes and 39 edges, with species such as *Filifactor alocis*, *Tannerella forsythia*, and *Peptostreptococcus stomatis* exhibiting higher degrees, indicating their relatively central roles in the primary co-occurrence subnetwork. Another subnetwork includes 7 nodes and 27 edges, primarily composed of *Eubacterium sulci*, *Mogibacterium diversum*, and *A.tannerae*, among which significant co-occurrence relationships are observed.

### 3.4 Strain-Level SNVs Linked to VSCs through Microbial Metabolic Pathways

In the primary model, nine pathways were nominally associated with halitosis at *P* < 0.05 after adjustment for age, gender, and BMI. After further adjustment for GI, eight pathways remained nominally associated with halitosis. As shown in Supplementary Table S2, these pathways were mainly involved in sulfur amino acid biosynthesis, acetyl-CoA fermentation to butanoate, nucleotide degradation, etc. These findings suggest possible functional differences in halitosis-associated tongue-coating microbiomes and warrant further validation.

SNVs represent key genetic markers that reflect fine-scale genomic differences among strains within microbial communities. We further investigated whether strain-level SNV variation contributes to shaping the oral malodor-associated microbial phenotype. The Sankey diagram constructed a co-expression network linking SNVs, microbiota, metabolic pathways, and VSC gases, based on Pearson correlation analysis (|r| > 0.4, *P* < 0.05; Fig. 2B). Detailed SNV-associated correlations underlying this network are provided in Supplementary Table S3. For instance, SNV19 and SNV11 showed strong correlations with *A.tannerae* (r = 0.84, *P* < 0.001; r = 0.82, *P* < 0.001, respectively). Additionally, *A.tannerae* was significantly correlated with the superpathway of sulfur amino acid biosynthesis (r = 0.798, *P* < 0.001). This metabolic pathway, in turn, was associated with multiple VSCs, including H2S (r = 0.36, *P* = 4.54 × 10^-3^), (CH3)2S (r = 0.33, *P* = 1.01 × 10^-2^), and CH3SH (r = 0.32, *P* = 1.38 × 10^-2^). These findings suggest that halitosis-related microbial dysbiosis is a multi-level regulatory process driven synergistically by microbial composition, strain-level genetic variation, and metabolic function, ultimately influencing VSC gas levels.

**Fig. 2.**
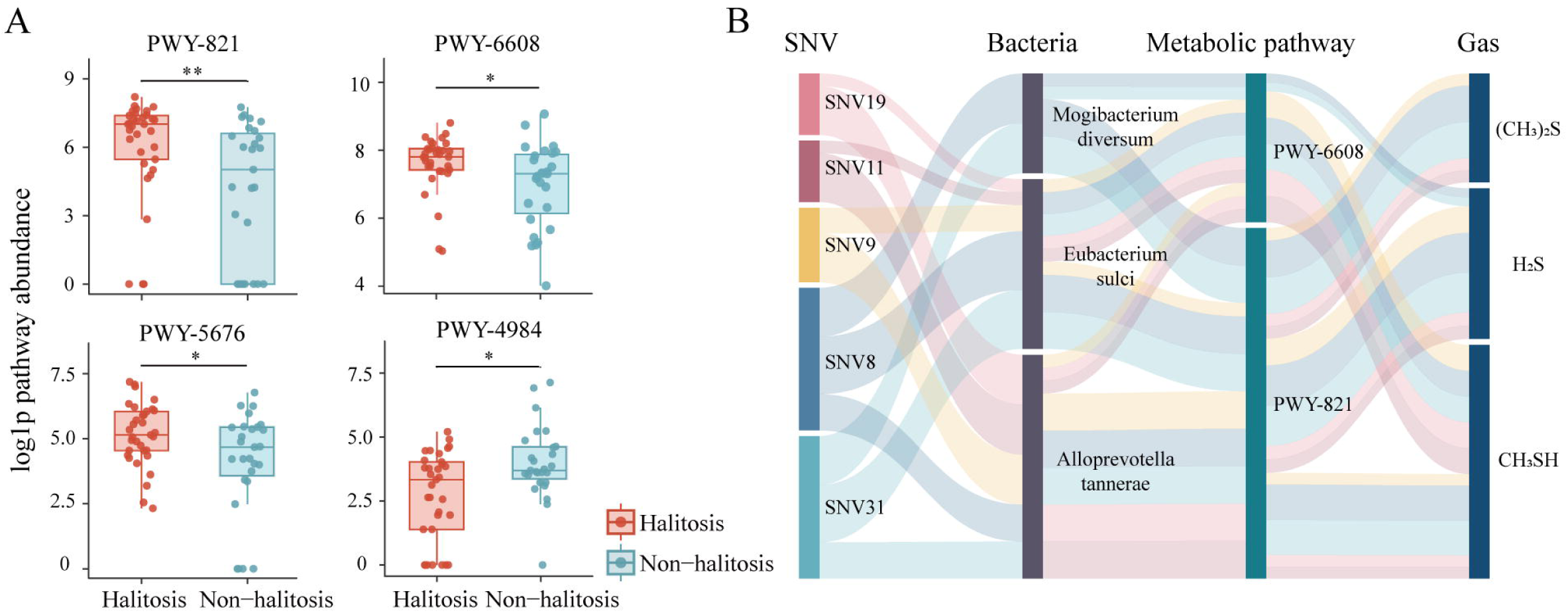
Strain-level SNV variation is linked to VSC-related microbial and functional signatures. (A) Predicted metabolic pathways significantly associated with halitosis after adjusting for gingival index. (B) Sankey plot focused on bacterial SNVs, microbial taxa, predicted metabolic pathways and gas production. The leftmost side represents bacterial SNVs, the middle layer represents intestinal microbiota and predicted metabolic pathways in sequence, and the rightmost side represents gas production.

### 3.5 Machine learning classification based on bacterial features and SNV-enhanced attributes

In the species-only random forest model, stability-adjusted variable importance analysis identified *E.sulci*, *Porphyromonas catoniae*, *Peptostreptococcus stomatis*, and *M.diversum* as the dominant bacterial predictors (Fig. 3A), and the model achieved good discriminatory performance with a cross-validated AUC of 0.856 and a 95% CI of 0.741–0.951 (Fig. 3B). These results indicate that species-level abundance profiles captured substantial halitosis-related discriminatory signals. To further examine whether the strain-level SNV signals derived from the SNV–microbiota–pathway–VSC association network contributed additional information, these SNV features were incorporated into the bacterial model. In the combined species-plus-SNV model, SNV8, SNV9, SNV11, and SNV19 ranked among the top contributors together with key bacterial taxa, including *E.sulci*, *P.catoniae*, *Peptostreptococcus stomatis*, and *M.diversum* (Fig. 3C). The combined model achieved a comparable but slightly higher AUC of 0.861, with a 95% CI of 0.756–0.948 (Fig. 3D). Although the improvement in AUC was modest, the redistribution of feature importance toward both species- and SNV-level predictors suggests that strain-level variation may provide complementary discriminatory information beyond species abundance alone.

**Fig. 3.**
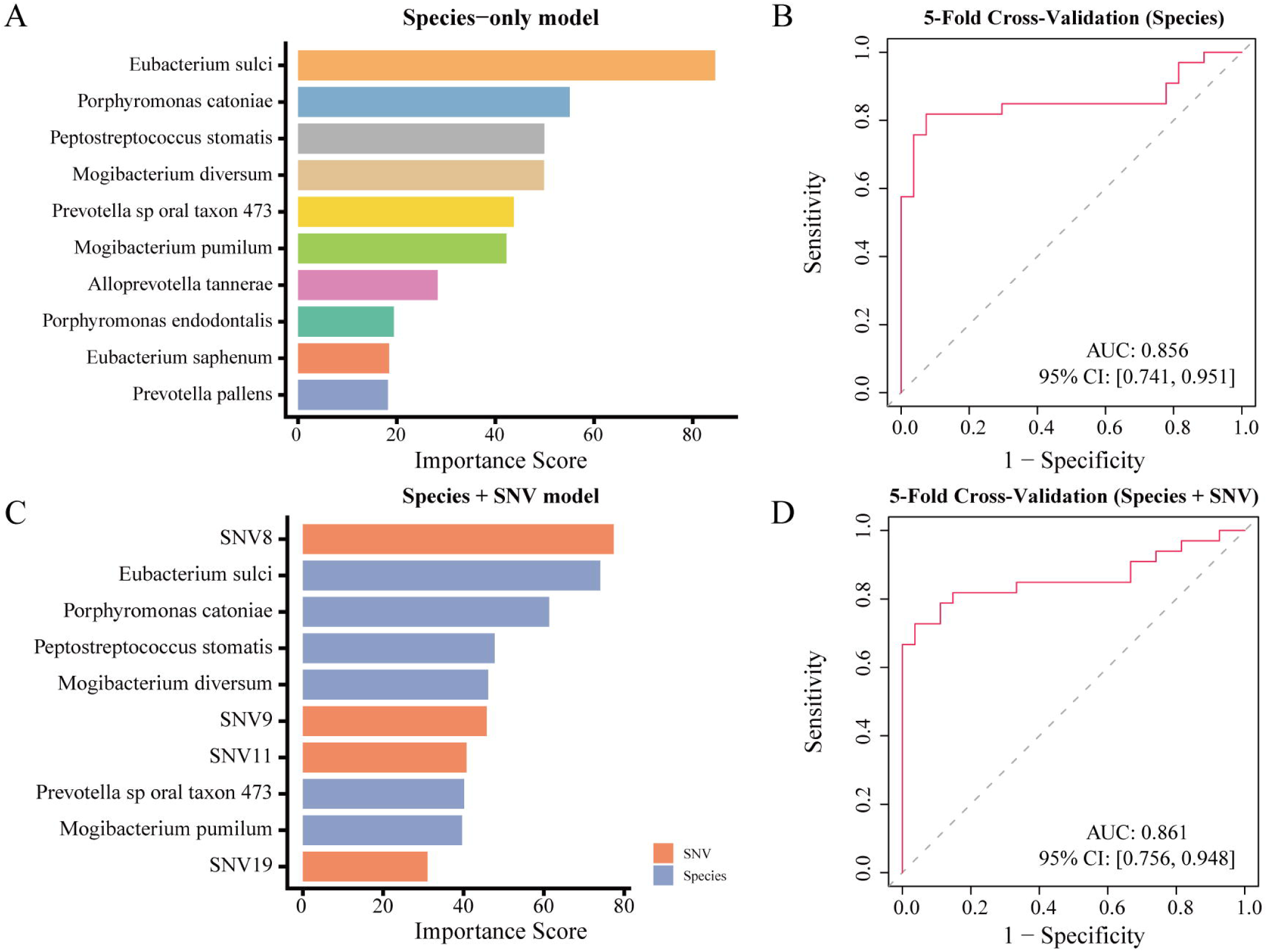
Feature contribution and predictive performance of the species-only and species-plus-SNV models. (A, C) Stability-adjusted feature importance rankings for the species-only model and the combined species-plus-SNV model, respectively. (B, D) ROC curves based on nested repeated five-fold cross-validation for the species-only model and the species-plus-SNV model, respectively. The diagonal line indicates the random classification baseline.

### 3.6 Correlation between AMPs and the halitosis microbiome

In addition, this study analyzed AMPs to determine whether changes in the halitosis-associated microecology are accompanied by alterations in the profile of potential functional molecules. The Venn diagram shows that the halitosis and non-halitosis groups share most candidate AMPs (c_AMPs), but each group also possesses a distinct set of specific c_AMPs (Fig. 4A). This suggests that, while the overall composition of AMPs is similar between the two groups, notable differences exist. Further differential analysis identified a total of 257 differential c_AMPs, of which 54 were significantly increased in the halitosis group, and 203 were significantly decreased (Fig. 4B). Based on *P*-value ranking, the study selected the top 10 most significantly different c_AMPs as important c_AMPs (ic_AMPs; Supplementary Table S4) for subsequent correlation analysis.

**Fig. 4.**
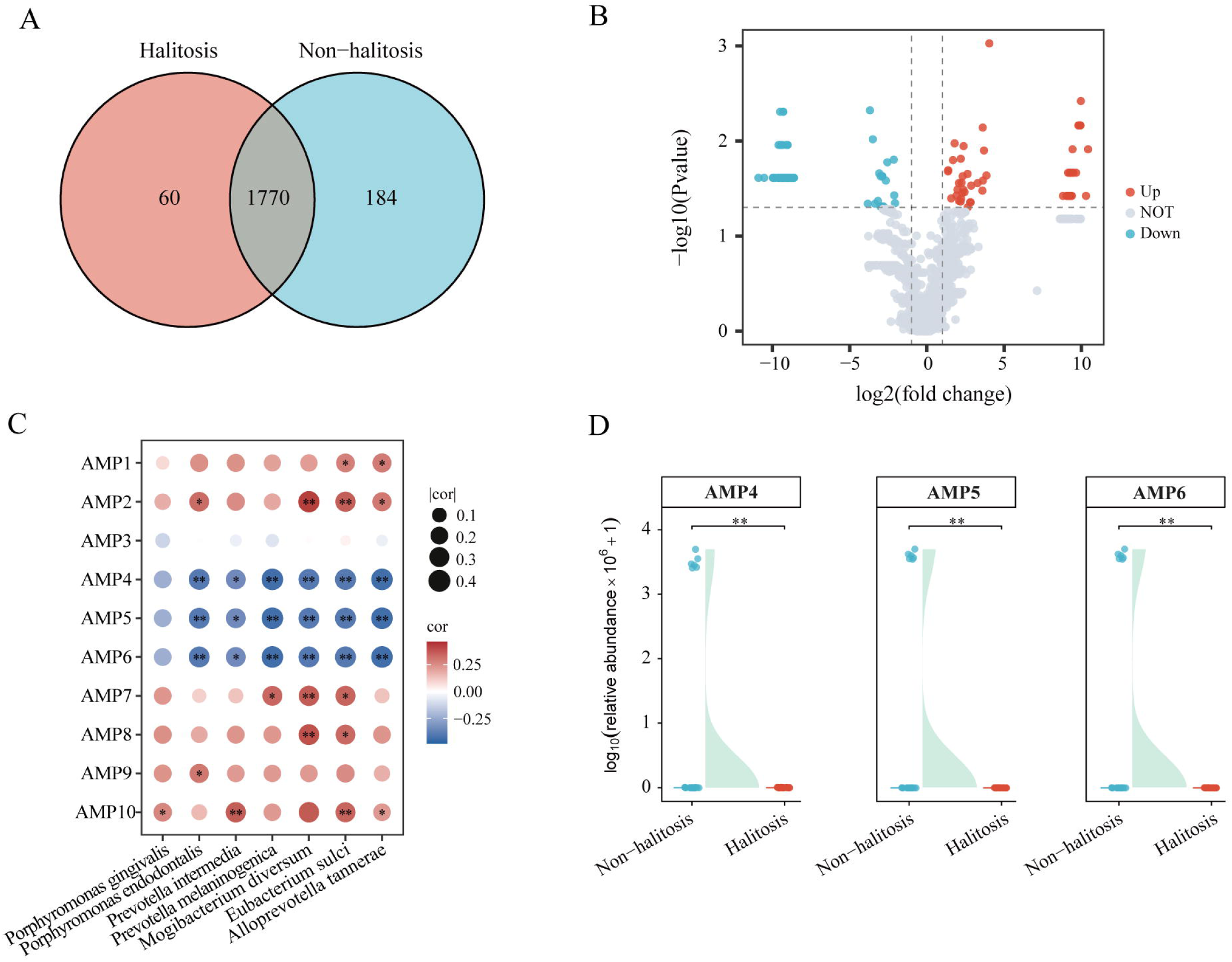
Differential characteristics of AMP spectra related to halitosis and their associations with key halitosis-causing bacteria. (A) Venn diagram of AMPs in the halitosis and non-halitosis groups. (B) Volcano plot of differential AMPs; red and blue indicate AMPs with increased and decreased abundance in the halitosis group, respectively, while gray represents AMPs without significant differences. (C) Bubble plot showing Spearman correlations between the top 10 ic_AMPs and halitosis-related bacteria. (D) Sample-level abundance distribution of AMPs in the two groups. The Wilcoxon rank-sum test was used for intergroup comparisons; \**P* < 0.05, \*\**P* < 0.01, \*\*\**P* < 0.001.

Subsequently, we evaluated the correlation between odor-causing bacteria (*P.gingivalis*, *Porphyromonas endodontalis*, *Prevotella intermedia*, *P.melaninogenica*, *A.tannerae*, *M.diversum*, and *E.sulci*) and ic_AMPs. The results showed that AMP4, AMP5, and AMP6 were significantly negatively correlated with these odor-causing bacteria except *P.gingivalis* (Spearman’s ρ < −0.3, *P* < 0.05; Fig. 4C), suggesting that these AMPs may exhibit an inverse pattern of abundance compared to the odor-causing bacterial communities. Further cloud plot analysis revealed that AMP4, AMP5, and AMP6 displayed sub-population detection characteristics in the non-halitosis group, with all three detected in only 7 out of 27 non-halitosis samples and nearly absent in the odor group (Fig. 4D). Combined with the negative correlation results with the odor-causing bacteria, these ic_AMPs are more likely to represent candidate AMP signals specifically present in certain individuals in the non-halitosis state, rather than showing a generally elevated and continuous abundance across the non-halitosis group.

### 3.7 Prediction of AMP protein function

The amino acid sequences of AMP4, AMP6, and AMP5 were submitted to the NCBI Antimicrobial Peptide Prediction Platform for functional analysis, but prediction results were generated only for AMP5. The prediction results indicated that AMP5 exhibited typical physicochemical characteristics of antimicrobial peptides, including enrichment in positively charged amino acids such as lysine and arginine, as well as hydrophobic residues such as valine, leucine, and isoleucine. The predicted amphipathic helical structure suggests a potential capacity to interact with negatively charged bacterial membranes, which may be associated with its putative antimicrobial activity. In addition, multiple cysteine residues within the sequence may contribute to spatial structural stability through potential disulfide bond formation. Overall, these findings suggest that AMP5 may possess putative broad-spectrum antibacterial potential and may serve as a candidate sequence for further experimental validation in the context of halitosis-associated oral bacteria.

## 4 Discussion

This study revealed that tongue-coating microbiomes in young adults with halitosis were characterized by species-level dysbiosis, strain-level SNV variation, and functional shifts related to sulfur amino acid metabolism and VSC production. Species-level bacterial features showed strong discriminatory performance, while network-derived SNVs provided complementary strain-resolved information linking odor-related taxa, metabolic pathways, and measured VSCs. Together with the identification of AMP-like molecules, particularly AMP5, these findings suggest that halitosis-associated dysbiosis involves coordinated changes in microbial composition, genetic variation, metabolic function, and peptide-associated ecological signals.

Our metagenomic analysis indicates that halitosis-associated tongue coating is characterized by extensive restructuring of the microbial community, as reflected by a distinct overall community structure and broad enrichment of differential species in the halitosis group. These enriched species were mainly distributed across *Bacteroidetes*, *Firmicutes*, and *Fusobacteria*, suggesting that halitosis-associated dysbiosis involves multiple phylogenetic groups rather than a single bacterial lineage [33, 34]. This pattern is consistent with the current ecological view of the oral microbiome as a dynamic polymicrobial ecosystem, in which disease-associated dysbiosis arises from alterations in community organization and collective functional capacity [35]. The tongue dorsum provides a particularly suitable ecological niche for this process, as its papillary architecture and relatively anaerobic surface facilitate the retention of microorganisms and exfoliated epithelial cells, thereby providing substrates and favorable microenvironments for VSC-producing communities [9]. In the present cohort, the higher tongue-coating score and oral hygiene index in the halitosis group further suggest that local ecological conditions may favor the accumulation and expansion of these microbial communities. Previous studies have similarly reported that species from *Fusobacterium*, *Actinomyces*, *Prevotella*, *Veillonella*, and *Solobacterium* were significantly more abundant in the halitosis group [10, 11]. In addition, longitudinal observations by Zhang *et al.* [36] further confirmed that tongue-coating microbial shifts may precede the clinical manifestation of halitosis, as children who later developed halitosis already exhibited distinct microbial succession patterns and baseline community separation during the 12-month follow-up. Taken together, these findings indicate that halitosis-associated tongue-coating dysbiosis represents a multi-taxon ecological remodeling process with potential functional implications for malodor production.

Although the above results revealed multi-species ecological remodeling patterns of the tongue microbiota in halitosis, taxonomic information alone is insufficient to clarify the mechanisms underlying malodor production. In fact, these changes in microbial community structure may influence the production of volatile sulfur compounds by altering microbial metabolic potential by regulating the metabolic potential of the microorganisms. In the present study, sulfur amino acid-related metabolism was significantly enriched in the halitosis group and was positively correlated with *E.sulci*, *M.diversum*, and *A.tannerae*, suggesting that compositional dysbiosis was accompanied by altered metabolic potential of the tongue-coating microbiota. This interpretation is supported by metatranscriptomic and multi-omics evidence showing that halitosis-associated tongue biofilms exhibit enhanced amino acid degradation, cysteine and methionine metabolism, and sulfide-related functional activity. Since sulfur-containing amino acids such as cysteine and methionine are important substrates for microbial production of volatile sulfur compounds, particularly hydrogen sulfide and methyl mercaptan, the enrichment of sulfur amino acid-related metabolism in our cohort indicates increased functional potential for VSC production. The bacterial taxa correlated with this pathway also have different degrees of prior support in oral-malodor ecology. *E.sulci* has been reported as one of the species most strongly associated with halitosis on the tongue dorsum [37], and *Alloprevotella* has been found enriched in halitosis-associated tongue-coating microbiomes in which bacterial community structure correlated with VSC gases [22]. Although direct halitosis-related evidence for *M.diversum* remains limited, this species was originally isolated from human oral sites, including tongue plaque and necrotic dental pulp, consistent with an anaerobic oral niche [38]. Collectively, these findings suggest that halitosis is associated with coordinated shifts in both microbial composition and metabolic potential, particularly toward sulfur amino acid-related metabolism and increased VSC-producing capacity.

Additionally, species-level community analysis can identify bacterial groups associated with halitosis, but it cannot determine whether intra-species variation contributes to odor-associated functional potential. Although recent studies have linked halitosis to microbial taxa, functional pathways, and malodor-related metabolites, strain-level genetic variation remains largely unexplored. In the present study, the SNV-based correlation network connected strain-level genetic markers with oral anaerobic taxa, including *E.sulci*, *M.diversum*, and *A.tannerae*, as well as sulfur amino acid-related pathways and measured VSCs. This pattern suggests that the SNV markers may reflect strain-level variation associated with sulfur amino acid-related metabolic potential, a layer of information that cannot be inferred from taxonomic enrichment alone [39, 40]. Similar strain-level effects have been reported in other oral diseases. For example, strain differences in *P.gingivalis* have been associated with distinct virulence-related features and disease severity in periodontitis [41], and whole-metagenome sequencing has revealed strain-specific associations with functional profiles in dental caries [42]. These findings indicate that disease-associated oral taxa should not be assumed to be functionally uniform at the species level. Therefore, the SNV-associated network identified here provides a strain-resolved extension to the species- and pathway-level findings, suggesting that strain-level variation may further contribute to the functional heterogeneity of halitosis-associated tongue-coating microbiota.

Building on the strain-level variation described above, the inverse association between AMP-like molecules and odor-associated taxa suggests that antimicrobial peptide profiles may represent an additional ecological factor shaping halitosis-associated tongue biofilms. In our cohort, AMP4, AMP5, and AMP6 were significantly negatively correlated with multiple halitosis-related anaerobes, including *P.endodontalis*, *P.intermedia*, *P.melaninogenica*, *A.tannerae*, *M.diversum*, and *E.sulci*. Rather than indicating direct inhibition of each taxon, this consistent correlation pattern may reflect a broader peptide-associated constraint on halitosis-related anaerobic communities. This interpretation is supported by previous studies showing that oral host-derived AMPs, including β-defensins and LL-37, exhibit antibacterial activity against representative oral anaerobes such as *P.gingivalis* and *P.intermedia*, suggesting that AMP-mediated selective pressure may influence taxonomically related or ecologically similar organisms within oral biofilms [43, 44]. In parallel, commensal-derived bacteriocin-like molecules provide another relevant model for AMP-like ecological regulation, as Streptococcus salivarius K12 and M18 have been reported to inhibit halitogenic oral bacteria, suppress VSC release, and reduce virulence-associated protease activity [45–47]. Together with their preferential detection in non-halitosis samples and near absence in halitosis subjects, these findings suggest that AMP-like molecules, particularly AMP5, may not simply be passive molecular features of the tongue biofilm, but may reflect a peptide-associated ecological state that is inversely linked to the expansion of halitosis-related anaerobic communities. AMP5 is particularly relevant in this context because its predicted cationic and amphipathic properties are consistent with common structural features of many antimicrobial peptides, which often interact with bacterial membranes through electrostatic and amphipathic mechanisms [48]. However, these physicochemical predictions, together with the observed negative correlations, are insufficient to establish direct antibacterial activity. Thus, AMP5 should currently be interpreted as a candidate AMP-like marker associated with a non-halitosis microbial state, and functional assays using synthetic AMP5 and representative anaerobic isolates or mixed-species tongue biofilms are needed to determine whether it directly inhibits target taxa or reduces VSC production.

Compared with conventional 16S rRNA-based profiling, shotgun metagenomic sequencing not only improved species- and pathway-level resolution, but also enabled the identification of SNV markers that captured intra-species genetic variation associated with key odor-related taxa, sulfur amino acid metabolism, and VSC production. Nevertheless, several limitations should be acknowledged in this study. The sample size was relatively limited, and the predictive value of SNV features requires validation in larger independent cohorts. Moreover, the cross-sectional design cannot establish causality, and the predicted AMP5 candidate still requires functional verification using synthetic peptide assays and mixed-species tongue biofilm models. Future studies integrating longitudinal sampling, strain-resolved metagenomics, metabolomics, and functional experiments will be necessary to clarify how SNV variation and AMP-like molecules contribute to halitosis development and prediction.

## 5 Conclusion

In summary, this study provides metagenomic evidence that halitosis-associated tongue-coating dysbiosis involves coordinated alterations in microbial composition, strain-level genetic variation, sulfur-related metabolic potential, and AMP-like molecular profiles. These findings provide a basis for a deeper understanding of the microbial mechanisms underlying oral malodor.

## Declarations

### Ethics approval and consent to participate

This study was approved by the Ethics Committee of Guangxi Medical University (Approval No. 2024 KY0226). Written informed consent was obtained from all participants for the collection and use of their clinical information and samples for sequencing analysis. All procedures involving human participants were conducted in accordance with the Declaration of Helsinki and relevant guidelines and regulations.

### Consent for publication

Not applicable.

### Data Availability statement

The datasets generated and analysed during the current study have been deposited in the European Nucleotide Archive (ENA) under Project accession number PRJEB115197.

### Authors’ Contributions

Xiang Li contributed to data analysis, data interpretation, and original manuscript drafting. Haishan Zhang and Xiaojun Wang contributed to sample collection, data curation, and manuscript preparation. Honglin Qin and Lan Nan performed sequencing experiments. Zanjun Wei and Zhong Kuang critically revised the manuscript. Xiaojuan Zeng contributed to literature review and supervision. Xiaochun Chen contributed to study design, manuscript revision, and project administration. All authors reviewed the manuscript.

## Acknowledgements

None.

