## Supplementary Materials for "A Study on Strain-Level SNV Signatures in Tongue Coating Microbiota Associated with Halitosis"

**Table S1.** Comparison of demographic and oral health characteristics between halitosis and non-halitosis participants

**Table S2.** Metabolic pathways nominally associated with halitosis in two adjusted models.

**Table S3.** Mapping information of key strain-level SNVs.

**Table S4.** Top 10 halitosis-associated antimicrobial peptide sequences ranked by P value.

**Fig. S1** Principal coordinates analysis of microbial community structure before and after batch correction.

**Fig. S1 Principal coordinates analysis of microbial community structure before and after batch correction.** The sequencing batch explained 1.7% of the total variation before correction, which decreased to 1.6% after correction.

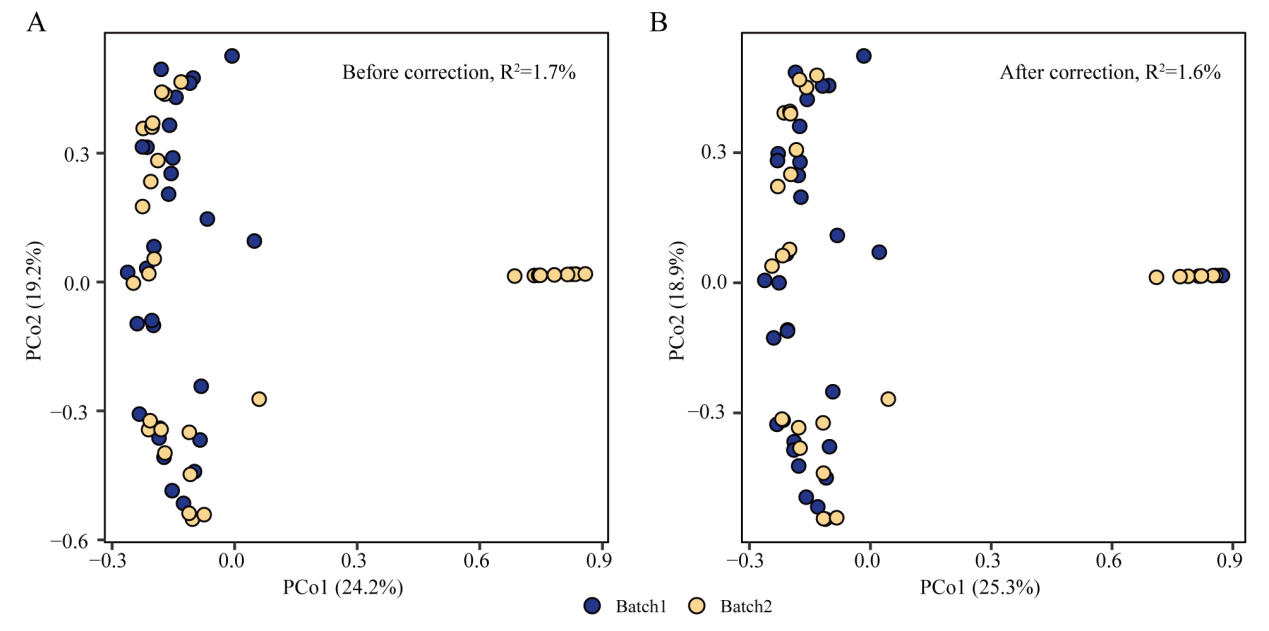
